# Tail-dependent superinfection exclusion between phage satellites

**DOI:** 10.64898/2026.12.20.775658

**Authors:** Marize Rizkalla, Yamini Mathur, Kimberley D. Seed

## Abstract

Mobile genetic elements encode diverse defense systems that protect bacterial hosts from phage predation and shape microbial evolution. In *Vibrio cholerae*, a family of phage satellites known as phage-inducible chromosomal island-like elements (PLEs) defends the bacterial population by restricting the dominant lytic phage ICP1. While distinct PLE variants circulate among clinical *V. cholerae* isolates, sequenced natural isolates to date harbor only a single PLE variant. Here, we investigated the molecular barriers that prevent multiple PLEs from co-existing within the same genome and identified SepA, the first superinfection exclusion protein encoded by a phage satellite. We demonstrate that SepA is a membrane-localized protein that selectively inhibits the transduction of specific PLE variants based on the composition of their tail modules. PLEs are the first satellite family shown to assemble chimeric transducing virions. To achieve this, they selectively incorporate satellite-encoded structural components, including the tape measure protein, into the phage tail scaffold. Our results show that chimeric tail assembly is a conserved feature across PLE variants and dictates susceptibility to SepA downstream of initial adsorption. Although ectopic SepA expression provides robust exclusion, native SepA expression is limited under standard laboratory conditions. Consequently, distinct PLE variants can still efficiently transduce into PLE(+) *V. cholerae* and co-occupy a single host cell. Collectively, our work reveals satellite superinfection exclusion mediated by SepA and shows that chimeric tail substitution serves as a structural mechanism for satellites to discriminate between invading phages and competing satellites.

**IMPORTANCE:** Phage satellites are widespread mobile genetic elements that hijack phages for their own mobilization, profoundly influencing bacterial evolution and bacteria-phage dynamics. Although many bacteria harbor multiple phage satellites, mechanisms underlying satellite-satellite interactions within a single host remain largely unexplored. Here, we report the discovery of SepA, the first superinfection exclusion protein encoded by a phage satellite. SepA localizes to the bacterial membrane and selectively restricts satellite acquisition by targeting a distinct structural feature of satellite tails. We show that, like prophages, phage satellites defend their intracellular niche against related elements. Furthermore, we identify phage-tail remodeling by satellites as a key strategy for these sub-viral parasites to distinguish and selectively block infection by competing satellites but not their essential inducing phages.

## INTRODUCTION

Horizontal gene transfer drives microbial evolution by enabling genetic exchange across bacterial populations, a process frequently facilitated by diverse mobile genetic elements (MGEs). Phage satellites are a distinct group of MGEs that depend on helper phages to mobilize between hosts and often encode beneficial traits such as virulence factors, antibiotic resistance, or anti-phage defense systems (1). In *Vibrio cholerae*, the causative agent of the diarrheal disease cholera, MGE dynamics strongly shape the evolution and fitness of pandemic lineages (2, 3). The dominant lytic phage ICP1 frequently preys upon *V. cholerae* in clinical specimens (4, 5); however, the bacterium can acquire a phage satellite termed a phage-inducible chromosomal island-like element (PLE) to defend itself (6, 7). Upon infection by ICP1, PLE is induced to excise from the host chromosome, replicate, and restrict phage progeny production, thereby protecting the surrounding bacterial population from phage infection (8, 9). Once new satellite virions assemble, cell lysis releases PLE particles to transduce to neighboring hosts, where the satellite-encoded integrase mediates site-specific integration into the bacterial chromosome (10).

To spread effectively, phage satellites must mobilize their genomes using structural components hijacked from their helper phage. Many satellite families, including PLEs, manipulate phage capsid assembly by forcing the assembly of smaller capsids that accommodate the satellite genome while excluding the larger phage genome (1). Uniquely, PLEs are the first phage satellite family known to additionally manipulate phage tail assembly (11). Rather than relying entirely on phage-encoded tail machinery, PLEs encode structural tail component(s) that substitute into the phage-encoded tail scaffold, which attach to capsids to produce functional chimeric transducing virions (11). The tape measure protein (TMP) of tailed phages dictates tail length (12, 13) and facilitates inner membrane penetration during genome delivery into the host cytoplasm (14). Prior work established that a representative PLE with a Type I tail module (PLE11) constructs chimeric virions by incorporating its satellite-encoded TMP while excluding the phage-encoded counterpart (11). However, PLE tail modules cluster into two distinct sequence groups, Type I and Type II, that encode divergent TMPs sharing less than 25% amino acid identity (11). Whether PLEs with Type II tail modules also assemble chimeric virions using their distinct TMPs, and why PLEs expend genetic real estate to substitute phage tail machinery when ICP1 already produces functional tails, remain fundamental open questions.

Genomic surveillance of clinical *V. cholerae* isolates has identified eleven distinct PLE variants that exhibit dynamic patterns of emergence, circulation, and replacement over time (11, 15). PLE diversification is driven, in part, by a perpetual coevolutionary arms race with ICP1. As PLE restricts phage progeny production, ICP1 evolves variable counterdefenses to evade satellite-mediated inhibition (6, 16, 17); in turn, PLE variants evolve to subvert these phage-encoded anti-PLE mechanisms (16, 17, 11). While some of this genomic variation serves to overcome phage counterdefenses, other variable regions, most notably the distinct Type I and Type II tail modules, have no known role in subverting ICP1, leaving the evolutionary driver of tail diversity unclear.

Because individual PLE variants encode distinct mechanisms to counter different phage-encoded anti-PLE mechanisms, harboring multiple PLEs simultaneously would theoretically provide *V. cholerae* with broader anti-phage protection. However, natural *V. cholerae* isolates consistently harbor only a single PLE variant (15). This mutual exclusivity is striking when compared to other phage satellite families, such as the well-studied *Staphylococcus aureus* pathogenicity islands (SaPIs), where co-residence of multiple elements is common despite sharing only five potential chromosomal integration sites (18). In contrast, PLEs integrate site-specifically via two distinct integrases: the PLE2-type integrase targets a single locus (VCA0581), while the PLE1-type integrase targets a sequence embedded in the *V. cholerae* repeat in the superintegron, providing over 100 potential integration sites (7, 15). Because chromosomal integration sites are not limiting, specific molecular barriers likely restrict the stable co-existence of multiple PLEs. In bacteriophages, superinfection exclusion (SIE) mechanisms commonly enforce mutual exclusivity, where resident phages encode membrane- or cell surface-associated proteins to block secondary phage entry (19). Whether phage satellites employ SIE systems to restrict secondary satellite superinfection acquisition remains unknown.

Here, we investigate the barriers to PLE co-existence in *V. cholerae* and identify SepA, representing, to our knowledge, the first SIE protein encoded by a phage satellite. We demonstrate that SepA is a membrane-localized protein that selectively restricts transduction of PLE variants bearing the Type II tail module while sparing ICP1 and PLEs with the Type I tail module. Although ectopic SepA expression provides robust exclusion, limited native expression under standard laboratory conditions enabled us to generate multi-PLE *V. cholerae* strains, demonstrating that distinct PLE variants can indeed co-occupy the same host cell. Overall, this work establishes SepA as a selective barrier to satellite superinfection and reveals that chimeric tail assembly provides a functional mechanism for satellites to discriminate between invading phages and competing secondary satellites.

## RESULTS

### Identification of SepA as a PLE-encoded mediator of SIE

Most well-characterized SIE systems are mediated by prophage-encoded membrane proteins that block secondary infections by similar phages (19). To determine whether PLEs employ a similar strategy to prevent superinfection by other PLEs, we bioinformatically searched all 11 known PLE genomes for uncharacterized proteins predicted to contain transmembrane domains. This *in silico* screen across PLE variants identified only two candidates: the previously characterized LidI, which facilitates accelerated cell lysis (20), and an uncharacterized 164-residue protein which, based on our functional characterization described below, we designated SepA. While not universally conserved across all PLE variants, *sepA* is present in a subset of PLEs, specifically PLEs 3, 4, 5, 6, and 10.

To evaluate the functional role of SepA in PLE SIE, we ectopically expressed *sepA* derived from PLE4 from an inducible, low-copy plasmid in a PLE(-) *V. cholerae* host. We then monitored the transduction efficiency of a panel of PLE variants into this strain compared to a recipient with an empty vector control. Strikingly, we found that SepA expression led to a significant ∼100-fold reduction in the successful acquisition of PLEs 3, 4, and 5 (Fig. 1A). In contrast, the transduction of other tested PLE variants —including PLE10, which also encodes its own *sepA* allele—remained unaffected. These results suggest that SepA functions as a specific SIE factor that restricts the entry of a subset of PLEs, indicating that PLEs may be categorized into distinct interference groups based on their susceptibility to SepA.

**FIG 1.**
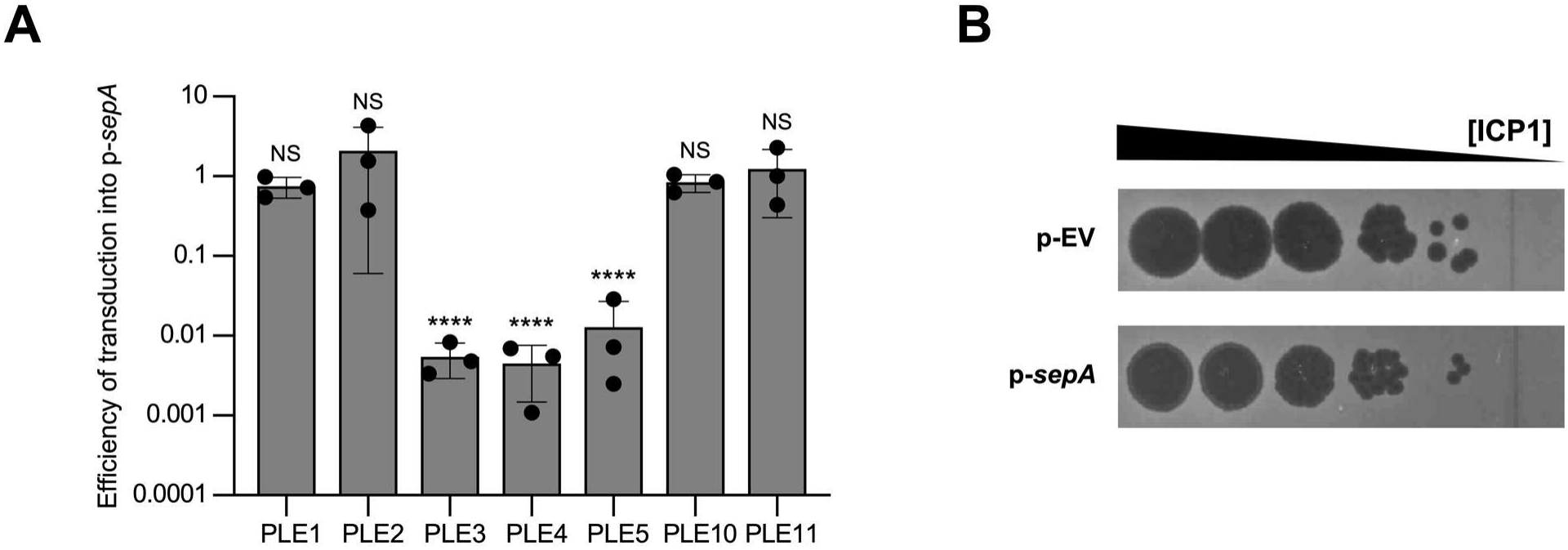
SepA inhibits the transduction of specific PLE variants. (**A**) Relative transduction efficiency of the indicated PLE variant into PLE(-) *V. cholerae* expressing the PLE4 allele of *sepA* (p-*sepA*). Efficiency is calculated as the ratio of transductants in the p-*sepA* host relative to PLE(-) *V. cholerae* with an empty vector control. Data are mean ± s.d. (n = 3 biological replicates). Statistical analyses are results of unpaired t-tests compared with the empty vector (NS = not significant, ****P< 0.0001). (**B**) Representative plaquing (dark spots) of ten-fold serial dilutions of ICP1 on a lawn of PLE(-) *V. cholerae* harboring p-*sepA* or an empty vector control (p-EV) (grey backgrounds). Biological replicates (n = 3) are shown in Fig. S1D.

Given that SepA restricts satellite transduction, we next examined its potential to inhibit ICP1 infection. PLEs encode a suite of inhibitors that target several stages of the ICP1 lifecycle, including DNA replication (NixI), capsid assembly (TcaP), genome packaging (Gpi), and tail assembly (Rta) (11, 21–23). While each of these factors is independently sufficient to inhibit ICP1, it is unclear if they represent the full repertoire of PLE-encoded anti-phage inhibitors. Interestingly, we found that ICP1 plaque formation was completely unaffected by SepA expression (Fig. 1B). This indicates that while SepA restricts the acquisition of certain PLEs, it does not interfere with the helper phage’s ability to successfully deliver its genome and complete its lytic cycle. These data suggest that SepA’s inhibitory activity is specific to restricting secondary satellite transduction.

Given that *sepA* is present in multiple PLE variants, we sought to determine whether distinct alleles exhibit phenotypes that differ from the representative allele found in PLE4 (Fig.1). The SepA proteins from PLE5 and PLE6 are 100% identical at the amino acid level; therefore, we used the PLE5 allele as a representative, along with SepA alleles from PLE3 and PLE10, which each share >95% amino acid identity with SepA from PLE4 (Fig. S1A). We selected PLE1 and PLE4 to represent SepA-resistant and SepA-sensitive variants, respectively. All SepA alleles tested resulted in a similar ∼100-fold reduction in PLE4 transduction, with little to no observed effect on PLE1 (Fig. S1B). Consistent with our previous observations, no SepA allele interfered with ICP1 plaquing (Fig. S1C). Ultimately, these findings identify *sepA* as the first example of a SIE gene encoded by a phage satellite. By restricting the acquisition of secondary PLEs, SepA likely contributes to the mutual exclusivity of PLEs observed in clinical *V. cholerae* isolates.

### Susceptibility to SepA-mediated exclusion is determined by the PLE tail module

To investigate the basis of SepA’s selective inhibition of PLE transduction, we performed a comparative genomic analysis of the 11 known PLEs. Previous bioinformatic analyses established that the genes encoding PLE-specific structural tail components cluster into two distinct sequence groups designated as Type I and Type II tail modules (Fig. 2A) (11). By mapping our transduction data onto these established groups, we observed a striking correlation between SepA susceptibility and the PLE tail module (Fig. 2A). Specifically, PLEs susceptible to SepA-mediated exclusion (PLEs 3, 4, and 5) all possess a Type II tail module, whereas all tested variants possessing a Type I tail module (PLEs 1, 2, 10, and 11) remained resistant (Fig. 1A and 2A). These observations, particularly for PLE10, which encodes *sepA* but remains resistant, suggested that susceptibility is dictated by the tail module rather than the PLE backbone or the presence of *sepA*.

**FIG 2.**
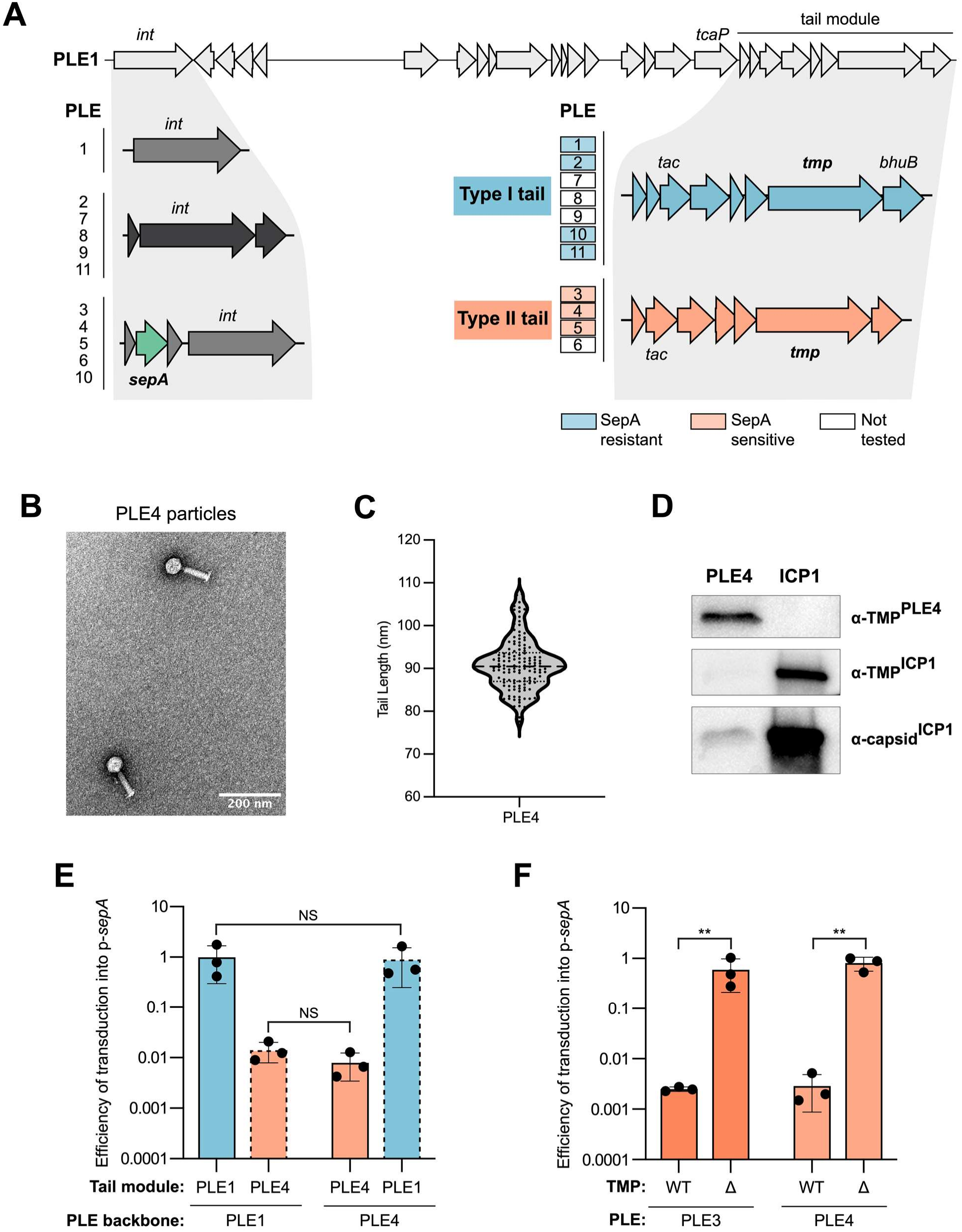
SepA restricts PLE variants dependent on their tail module. (**A**) Schematic representation of shared genomic synteny between PLE variants, with PLE1 used as a representative (top). Left: PLEs grouped according to the architecture of the integrase (*int*) containing module (where *sepA* is located). Right: PLEs grouped by their tail type. Colors indicate resistance (blue) or sensitivity (orange) to SepA. Grouped PLEs share >90% amino acid identity across all genes in that operon. Genes encoding predicted or known tail proteins (tail assembly chaperone (*tac*), tape measure protein (*tmp*), and baseplate hub (*bhuB*) are labeled (11) (**B**) Representative transmission electron micrograph (TEM) of PLE4 particles. For an additional replicate and uncropped images see Fig. S2A. (**C**) PLE4 particle tail lengths measured from TEM images of purified virions. Each dot represents an individual PLE4 particle (n=130); the dashed lines are the mean and quartiles. (**D**) Western blot of purified PLE4 and ICP1 virions for the indicated structural components. For gel source data and data for an additional biological replicate, see Fig. S2B. (**E**) Relative transduction efficiency of PLE1 and PLE4 wild-type (WT) and tail module-swap variants into PLE(-) *V. cholerae* expressing SepA compared to an empty vector control. Dashed bars indicate PLEs with a swapped tail module. (**F**) Relative transduction efficiency of PLE3 and PLE4 WT and their Δ*tmp* derivatives into PLE(-) *V. cholerae* expressing SepA compared to an empty vector control. For E and F, data are mean ± s.d. (n = 3 biological replicates). NS = not significant, **P< 0.01 (unpaired t-tests).

Previous biochemical and structural analysis of PLE11 (Type I tail module variant) revealed its ability to assemble functional chimeric transducing particles. These particles incorporate satellite-encoded structural proteins, specifically the PLE-encoded tape measure protein (TMP) and baseplate hub protein (BhuB), replacing their phage-encoded counterparts (11). While all PLE variants encode a predicted TMP and an associated tail assembly chaperone (TAC), these proteins are highly divergent between tail types (<25% amino acid identity) (11). However, within each tail type, these structural proteins remain highly conserved (>90% identity) (11). Given these structural parallels, we hypothesized that chimeric tail assembly is a conserved mechanism across all PLEs, including those with the Type II tail module. Because TMP sequence length determines the physical length of the tail (12, 13), and PLE4’s predicted TMP is 95 amino acids shorter than that of ICP1, we reasoned that PLE4 would also construct shorter tails by incorporating its own TMP (11). Transmission electron microscopy (TEM) of purified PLE4 virions confirmed that PLE4 particles possess distinctly shorter tails (91 nm) than has been established for ICP1 (108 nm) (11), consistent with the expected structural impact of incorporating the shorter PLE-encoded TMP (Fig. 2C). Furthermore, western blot analysis of purified PLE4 virions confirmed the specific incorporation of the PLE4 TMP in transducing particles, while ICP1’s TMP was excluded (Fig. 2D). These data establish that PLEs with a Type II tail module, like those with a Type I tail module, construct chimeric virions through the substitution of the phage-encoded TMP with their own satellite-encoded structural component.

Having established that both PLE tail types assemble chimeric virions with their respective TMPs, we next tested whether these divergent tail modules dictate SepA susceptibility. To do so, we engineered a genetic module swap between the PLE1 (Type I) and PLE4 (Type II) tails. Strikingly, SepA-mediated inhibition followed the tail type: transduction of both the PLE1 and PLE4 backbones was inhibited ∼100-fold only when they were equipped with the Type II tail module (Fig. 2E). To confirm that transducing particles were indeed incorporating the swapped components, we deleted the *tmp* gene from the strain containing the PLE4 backbone and the PLE1 Type I tail. The resulting ∼100-fold reduction in transducing particles (Fig. S3A) demonstrates that the PLE-encoded TMP is used for particle function, consistent with its incorporation into mature PLE particles in these tail-swap strains. Further, the viability of these engineered swaps demonstrates that PLE tail modules function as independent, interchangeable units that can be incorporated into a new PLE backbone.

We also observed that baseline transduction levels varied significantly between PLE variants. Under magnesium (Mg^2+^) supplementation, which was previously shown to stabilize PLE particles and enhance transduction (24), PLEs 1, 5, and 10 transduce approximately two orders of magnitude lower than PLEs 2, 3, 4, and 11 (Fig. S3C). While the reduced transduction of PLE5 is attributable to its truncated capsid-modifying scaffold (22), the diminished transduction levels of PLE1 and PLE10, which possess 100% identical tail modules, remain unexplained. Because other variants with Type I tail modules (PLE2 and PLE11) transduce efficiently, this defect is not an inherent phenotype of all PLEs with the Type I tail module, but rather specific to the PLE1/10 tail module. Our tail-swap experiments confirmed that this defect indeed maps to this specific tail module: equipping the PLE4 backbone with the PLE1 tail module resulted in a low transduction phenotype, while equipping PLE1 with the PLE4 module increased transduction (Fig. S3B). Crucially, despite these baseline efficiency differences, SepA-mediated inhibition remained strictly dependent on the presence of the Type II module, indicating that the tail module is the primary determinant of SepA susceptibility.

Finally, we sought to genetically identify the specific structural component targeted by SepA. Because SepA does not inhibit ICP1, we focused on PLE-encoded components that are substituted in the chimeric PLE virions in place of those encoded by the phage, specifically the TMP. While Type I tail module-containing PLEs encode both a TMP and BhuB, PLEs with Type II tail modules encode a highly divergent TMP (∼22% identity) and lack BhuB (11). Deletion of the TMP in PLE3 and PLE4 abolished SepA-mediated inhibition (Fig. 2F). However, this effect is likely due to a failure to assemble PLE chimeric tails, with the few remaining transducing particles (Fig. S4A) likely relying fully on ICP1’s tail components, which are not targeted by SepA. Furthermore, attempts to swap only the TMPs between Type I and Type II modules resulted in low transduction levels, comparable to those of Δ*tmp* mutants (Fig. S4B). Given the low sequence identity (<25%) between the two tail types, the low transduction levels likely reflect an incompatibility between the divergent TMPs and their respective additional tail components. Together, these results indicate that SepA specifically targets the Type II PLE tail, likely via an interaction with the Type II-specific TMP during genome delivery.

### SepA localizes to the bacterial membrane

Given that many SIE mechanisms function at the cell envelope, we investigated the subcellular localization of SepA in *V. cholerae*. Bioinformatic analysis predicted that SepA is a membrane protein containing three transmembrane domains, although it appears to lack a canonical signal sequence (Fig. S5A). To experimentally validate SepA’s membrane localization, we expressed a C-terminally StrepII-tagged SepA from an inducible plasmid in *V. cholerae.* The tagged construct retained its ability to inhibit PLE4 transduction >100-fold, identical to the untagged control (Fig. 3A).

**FIG 3.**
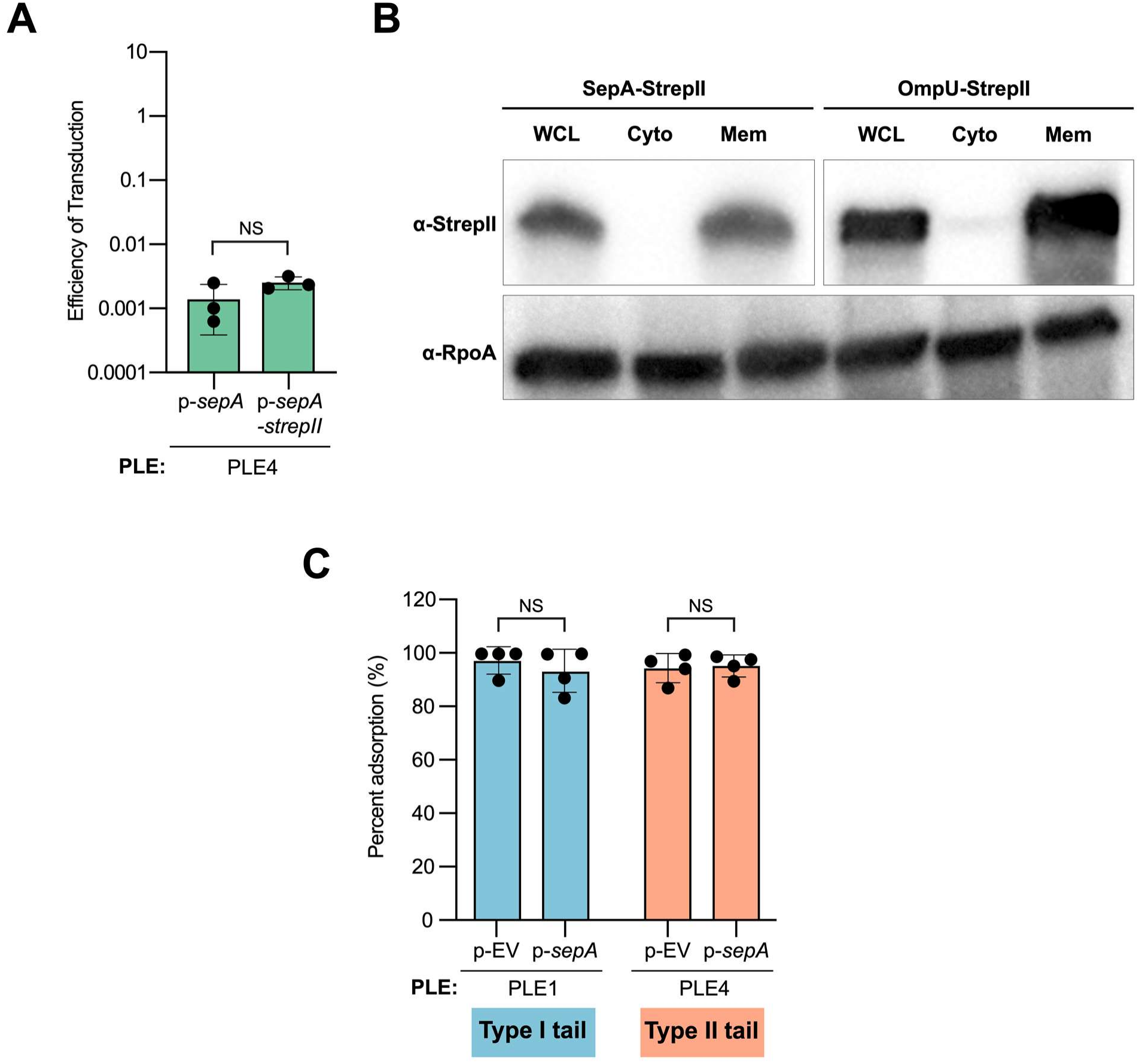
SepA is a membrane-localized protein. (**A**) Relative transduction efficiency of PLE4 into *V. cholerae* expressing *sepA* or *sepA*-*strepII* compared to an empty vector control. Data are mean ± s.d. (n = 3 biological replicates). NS = not significant (unpaired t-test). (**B**) Western blot analysis of subcellular fractions from cells expressing SepA-StrepII or OmpU-StrepII. RpoA serves as a cytoplasmic control. WCL: whole cell lysate; Cyto: cytoplasmic fraction; Mem: total membrane fraction. Blots are representative of n = 3 biological replicates, shown in Fig. S5B. (**C**) Percent adsorption of PLE1 and PLE4 particles onto *V. cholerae* expressing *sepA* compared to an empty vector. Data are mean ± s.d. (n = 4 biological replicates). NS = not significant (unpaired t-test).

We then performed subcellular fractionation to separate cytoplasmic and membrane fractions. We used the outer membrane protein OmpU and the RNA polymerase ⍺ subunit (RpoA) as membrane and cytoplasmic markers, respectively. SepA was strongly enriched in the membrane fraction, mirroring the localization of OmpU (Fig. 3B). RpoA was detected in both the cytoplasmic and membrane fractions, as reported in other fractionation studies, likely due to the high abundance and solubility of cytoplasmic proteins (25–28). These results suggest that SepA resides in the membrane to intercept incoming Type II PLE tails during the early stages of transduction.

The membrane localization of SepA led us to investigate whether it interferes with PLE particle attachment to the host surface. We hypothesized that SepA would not block initial adsorption, as PLE virions rely on ICP1’s tail fibers for receptor recognition, a feature confirmed experimentally in PLE11 and predicted across all PLE variants (11). Because ICP1 utilizes the *V. cholerae* O1 antigen as its receptor (5), any SepA-mediated modification or masking of this surface receptor, as commonly observed in lysogenic Pseudomonas phages (29, 30), would broadly block attachment of ICP1 and all PLE variants. Such non-specific activity would be inconsistent with the selective inhibition we observed against PLEs with Type II tails. Consistent with our hypothesis, SepA did not impair the adsorption of either PLE1 or PLE4 (Fig. 3C). These results demonstrate that SepA acts downstream of initial adsorption, likely blocking genome injection of PLEs with the Type II tails.

### Limited native SepA expression permits PLE co-occupancy

Although natural *V. cholerae* isolates have not been found to harbor multiple PLEs, we investigated whether a PLE(+) strain could be superinfected by a secondary PLE. We hypothesized that PLE(+) recipients encoding *sepA* (PLEs 3, 4, and 5) would inhibit the transduction of superinfecting PLEs with the Type II tails. To test this under controlled conditions, we generated a set of otherwise isogenic *V. cholerae* recipients, each harboring one PLE (PLEs 1-5) in the same genetic background, and then challenged these strains with either PLE1 (Type 1) or PLE4 (Type II). Contrary to our expectations, transduction efficiency was not reduced in any PLE(+) recipient, regardless of the presence of *sepA* or the tail type of the incoming PLE (Fig. 4A). Both PLE1 and PLE4 transduced into PLE(+) recipients with efficiencies comparable to the PLE(-) control, indicating that PLE SIE does not occur under these standard laboratory conditions.

**FIG 4.**
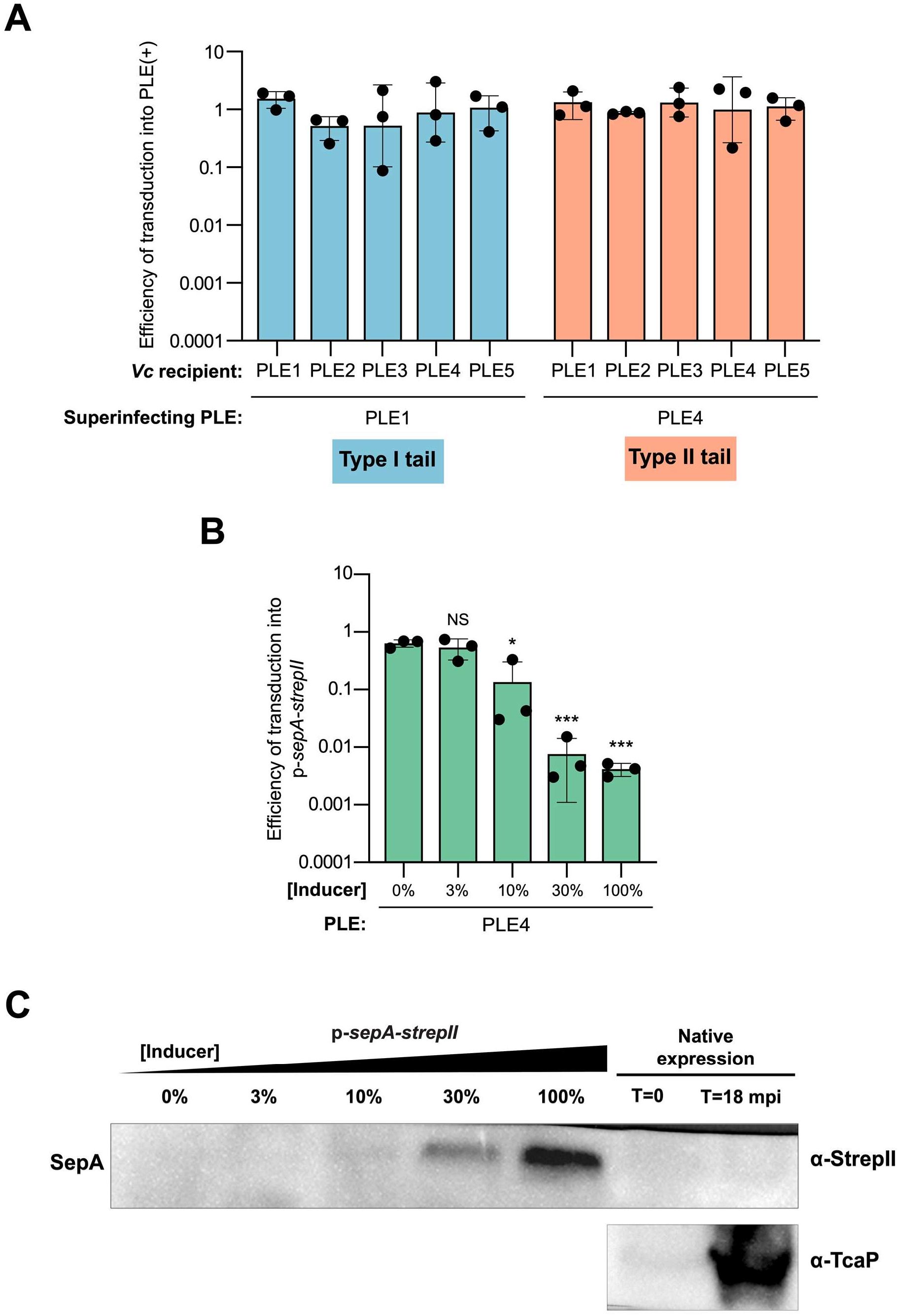
PLE co-occupancy is permitted by insufficient SepA expression from its native locus. (**A**) Relative transduction efficiency of PLE1 (Type I) and PLE4 (Type II) into PLE(+) *V. cholerae (Vc)* recipients containing the indicated PLE variant. Statistical analyses are results of unpaired t-tests comparing PLE4 transductions to PLE1 (NS = not significant). (**B**) Relative transduction efficiency of PLE4 into PLE(-) *V. cholerae* expressing *sepA-strepII* at increasing inducer concentrations. Efficiency is calculated relative to PLE(-) *V. cholerae* with the *strepII*-only vector control. Statistical analyses are results of unpaired t-tests using 0% induction as the control (NS = not significant, *P< 0.05, ***P< 0.001). For A and B, the data are mean ± s.d. (n = 3 biological replicates). (**C**) Western blot analysis comparing SepA-StrepII levels with increasing concentration of inducer versus the native PLE4 locus (T=0 (uninfected) and T=18 minutes post phage infection (mpi)). For induced SepA-StrepII samples, ∼10 µg of total protein was added, while ∼100-150 µg was loaded to assess native expression levels. TcaP levels serve as a control to confirm satellite activation upon phage infection. Blots are representative of n = 3 biological replicates, shown in Fig. S6.

Because our initial characterization of SepA relied on ectopic expression from a low-copy number plasmid, we investigated whether insufficient protein levels from the native *sepA* locus could explain the lack of exclusion. We tested the dose-dependency of SepA activity by monitoring PLE4 transduction into a recipient host expressing SepA-StrepII under increasing levels of induction. SepA exhibited clear dose-dependent inhibition, with partial inhibition of PLE4 transduction evident at 10% induction, even though protein levels remained largely undetectable by Western blot at this concentration (Fig. 4B–C). Full ∼100-fold inhibition was achieved at 30% and 100% induction (Fig. 4B), with protein levels clearly detectable at 30% induction or higher (Fig. 4C).

To assess native SepA protein levels, we generated a *V. cholerae* PLE4 strain encoding SepA-StrepII from its native locus. Despite loading ten-fold higher total protein than in the plasmid-based assays, SepA remained undetectable by Western blot in uninfected cells (Fig. 4C). Though our model for SepA as a SIE factor would necessitate that it be expressed independently of phage infection to block superinfecting PLEs, PLE gene expression is largely transcriptionally silent until activated by ICP1 infection (31). We therefore assessed SepA levels 18 minutes post-ICP1 infection but again saw no evidence of its expression (Fig. 4C). As a control, we monitored the late-expressed PLE protein TcaP (22, 31) to confirm that the satellite’s transcriptional program was successfully activated under these conditions. Because our dosage experiments showed that even nearly undetectable levels of SepA (10% induction) provide measurable exclusion, the lack of inhibition from its native locus confirms that SepA is not expressed at functional levels under these laboratory conditions.

Notably, while SepA does not restrict PLE superinfection from its native locus under laboratory conditions, these experiments provide the first experimental evidence that distinct PLE variants can co-occupy the same *V. cholerae* host. Prior to this work, it was not known whether a PLE(+) strain could serve as a recipient of a secondary satellite variant. Furthermore, despite the absence of detectable SepA levels under laboratory conditions, SepA remains a highly conserved factor across multiple PLE variants that exhibits interference specificity for the Type II PLE tail module. This targeting provides the first functional rationale for why PLEs uniquely manipulate helper phage tail assembly to construct chimeric particles, identifying the tail module as a key determinant for satellite-satellite interactions.

## DISCUSSION

Phage satellites are widespread, diverse mobile genetic elements that play a critical role in shaping phage-host dynamics, yet the functional interplay between satellites remains poorly understood. While many bacterial genomes harbor multiple satellites (32, 33), and co-residence can even be functionally required for satellite induction (18), PLEs appear to exhibit strict mutual exclusivity in natural *V. cholerae* isolates (15, 32). In this study, we investigated the barriers to PLE co-existence and identified SepA as the first SIE protein encoded by a phage satellite. We demonstrated that SepA is a membrane-localized protein that selectively restricts transduction of PLE variants with Type II tail modules, while leaving the helper phage ICP1 and Type I-tailed PLEs unaffected (Fig. 5). By confirming that Type II-tailed PLEs incorporate their satellite-encoded TMP into mature virions, our findings establish that chimeric tail assembly is a universal feature across PLE variants. Collectively, this work reveals that satellite-encoded structural tail components can dictate susceptibility to superinfection exclusion, providing a functional rationale for chimeric tail assembly in mediating satellite-satellite interactions.

**FIG 5.**
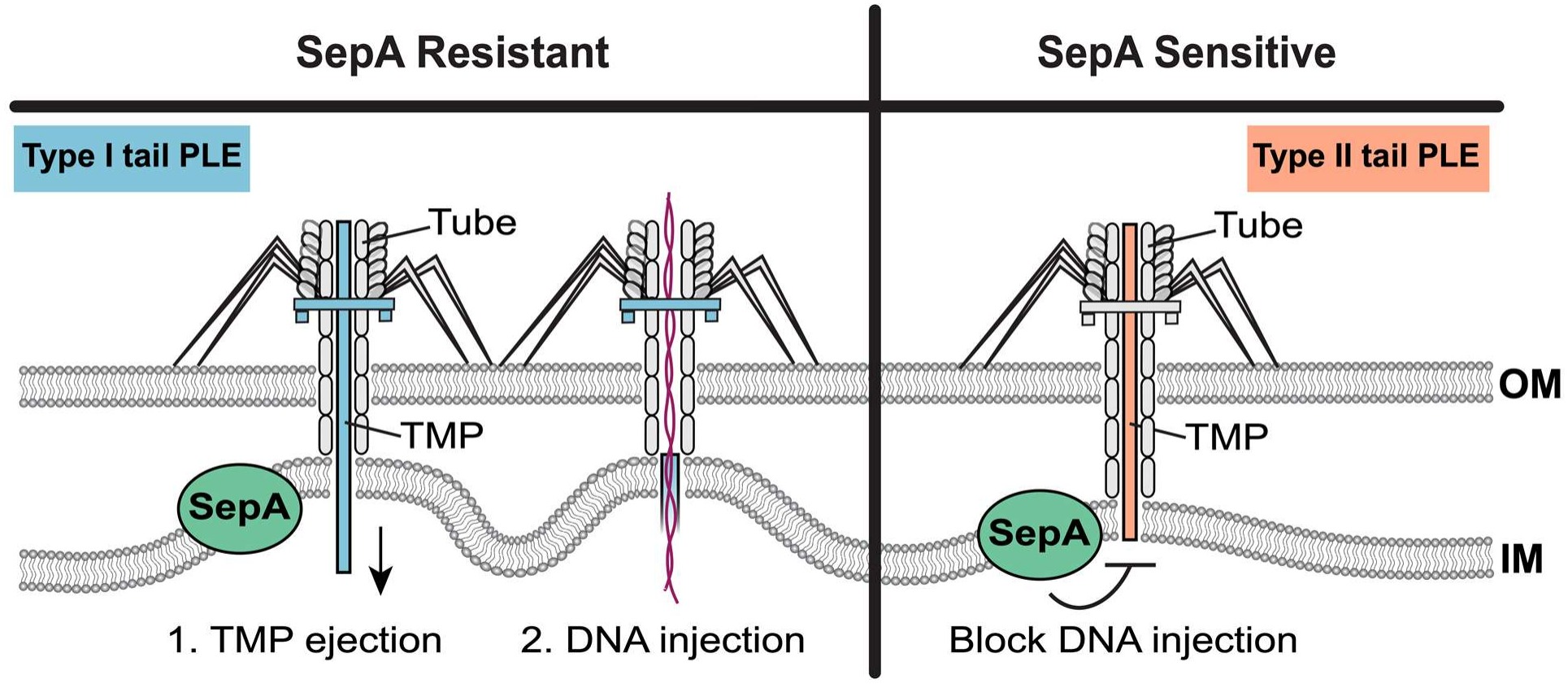
Proposed model for SepA-mediated selective superinfection exclusion activity against PLEs with Type II tails. SepA (green) is localized to the inner membrane (IM). **(Left) SepA resistant PLE transduction**: Following adsorption of Type I tail PLEs (blue tape measure protein (TMP) and baseplate) to the cell surface, sheath contraction drives the tail tube through the outer membrane (OM). The TMP is then ejected through the IM (Step 1) and bypasses SepA’s inhibitory activity, enabling successful translocation of PLE DNA (magenta) into the cytoplasm (Step 2). **(Right) SepA sensitive PLE transduction**: Following adsorption, sheath contraction, and OM penetration by the Type II tail PLE (orange TMP), SepA is predicted to interact with the TMP at the IM to bock DNA injection into the bacterial cytoplasm.

Our data point to the satellite-encoded TMP as the key determinant targeted by SepA to prevent genome delivery across the host cell envelope. SepA localizes strongly to the bacterial membrane without impairing PLE adsorption, suggesting it halts transduction during membrane penetration upon recognizing the Type II TMP (Fig. 5). The TMP has been extensively implicated in genome injection in both contractile phages like coliphage T4 (34) and noncontractile phages such as T5, HK97, and λ (35–37). Several prophage-encoded SIE systems inhibit genome delivery via similar mechanisms: Gp15 in *Escherichia coli* phage HK97 relies on specific TMP domains and a host membrane transporter to block DNA injection (37, 38), the lipoprotein Ltp in *Streptococcus thermophilus* phage TP-J34 targets the TMP of superinfecting phages (39), and most recently, direct structural evidence showed that the T4 IMM protein binds to the T4 TMP at the inner membrane to block entry (40). The parallel between these systems and SepA points to TMP targeting as an evolutionarily conserved strategy shared across phages and satellites.

Structural constraints within the tail module further underscore the central role of the TMP: swapping only the TMPs between Type I and Type II TMPs phenocopied a Δ*tmp* mutation, resulting in tails presumably composed exclusively of ICP1 components and a corresponding marked reduction in transduction efficiency. This defect suggests that the PLE TMP must maintain structural compatibility with other PLE-encoded tail components, such as the tail assembly chaperone or baseplate hub, to construct functional chimeric virions. Although the TMP is the most probable determinant of SepA’s selective activity, we cannot exclude the possibility that PLEs with Type II tail modules encode additional uncharacterized structural proteins that contribute to their exclusion phenotype. Despite repeated attempts, we were unable to assess the effect of SepA on PLE DNA injection using potassium efflux assays. Additionally, confocal fluorescence microscopy yielded inconsistent results, likely because current methods are not optimized for satellite transduction dynamics in *V. cholerae*.

Curiously, native SepA expression was undetectable under standard laboratory conditions, indicating that its expression is likely context-dependent. Perhaps in specific ecological niches, such as the human gut or aquatic environments, expression of SepA is induced. Even so, context-dependent SepA-mediated SIE alone does not explain the complete absence of co-occurring PLEs in natural *V. cholerae* isolates, given only a subset of PLEs encode SepA and that it targets Type II tail modules exclusively. Our finding that secondary PLEs transduce efficiently into PLE(+) hosts demonstrates that mutual exclusivity in nature is not caused by an absolute barrier to satellite acquisition. Instead, the rarity of multi-PLE strains likely reflects downstream competitive dynamics, or host fitness costs that limit the long-term stability of multi-PLE genotypes. Indeed, recent epidemiological evidence has associated the carriage of specific PLE variants with reduced disease severity in cholera patients (41), implying that satellite maintenance can impose a measurable fitness or virulence trade-off for its bacterial host. Intriguingly, PICMIs, a distinct family of phage satellites identified in *Vibrio* species, have also not been observed in the same genome (42). Because many non-*Vibrio* species host multiple satellites, this shared exclusivity suggests that *Vibrio* hosts may possess unique genetic or physiological constraints that limit the stable co-residence of multiple subviral elements. Nevertheless, the mosaic organization of circulating PLE genomes (7, 11, 15) strongly points to evolution via homologous recombination among distinct variants. This functional modularity was clearly demonstrated by our engineered tail module swaps, which yielded functional transducing particles. The viability of these engineered swaps highlights the potential for these modular exchanges to occur naturally through recombination. Transient co-occupancy must therefore occur periodically in nature, creating an evolutionary window for recombination and module shuffling before other mechanisms select for single-PLE lineages.

More broadly, our findings provide functional insight into why PLEs uniquely manipulate tail assembly and encode satellite-specific TMPs when their inducing phage already assembles a functional tail. Incorporating a distinct TMP may provide a mechanism for PLEs to distinguish an invading helper phage from competing satellite virions during genome delivery for selective exclusion. Under this proposed model, PLE permits entry of ICP1, which is essential for satellite mobilization, but selectively restricts superinfection of some PLE variants to minimize competition or interference between co-residing PLE variants. Additionally, encoding a distinct TMP may represent an adaptive strategy that allows PLEs to evade bacterial defense systems that target ICP1’s structural components. For example, the recently described membrane-bound phage defense system SNIPE cleaves phage DNA during injection by associating with the phage TMP and host entry proteins (43); substituting a distinct TMP could allow PLE virions to bypass similar host defenses during transduction. In summary, this work identifies SepA as a satellite-encoded superinfection exclusion factor, establishing chimeric tail assembly as a key driver of phage satellite evolution and interactions within bacterial hosts.

## MATERIALS and METHODS

### Bacterial strains and growth conditions

All *V. cholerae* strains used in this study were derived from strain E7946. Bacterial cultures were grown in lysogeny broth (LB) broth at 37°C with aeration or on LB agar plates with the appropriate antibiotics at the following concentrations: 100 µg/mL streptomycin, 75 µg/mL kanamycin, 50 µg/mL carbenicillin, 100 µg/mL spectinomycin, 2.5 µg/mL chloramphenicol in plates and 1.25 µg/mL chloramphenicol in liquid cultures for *V. cholerae*, or 25 µg/mL chloramphenicol when growing *E. coli*. For inducible expression, 1 mM isopropyl-β-D-thiogalactopyranoside (IPTG) and 1.5 mM theophylline (considered 100% inducer) were used, unless otherwise specified. The genotypes of all strains used in this study are included in Table S1.

### Strain construction and cloning

*V. cholerae* mutants were constructed using naturally competent *V. cholerae* that were transformed with DNA fragments from purified PCR products with overlapping arms of homology from the chromosome and the construct (44). To generate tail-swapped strains, PLE(+) *V. cholerae* strains were made naturally competent and transformed with purified PCR products containing the new PLE tail module marked with a kanamycin resistance cassette downstream of the last ORF. To make TMP-swapped strains, purified PCR products containing the new TMP were co-transformed into naturally competent PLE(+) *V. cholerae* strains along with another PCR product containing a trimethoprim resistance marker flanked by FRT recombinase sites in the chromosomal *lacZ* locus. Deletion strains were generated by replacing the target gene with a spectinomycin resistance marker flanked by FRT recombinase sites via natural transformation. Spectinomycin-resistant transformants were transformed with a plasmid containing a Flp recombinase to remove the spectinomycin resistance cassette, and then the strains were cured of the plasmid.

Plasmid constructs, using a pKL06.2 vector (a derivative of pMMB67EH), were assembled by Gibson assembly and electroporated into *E. coli* XL1-Blues. After sequence verification, plasmids were extracted, electroporated into *E. coli* S17s, and mated into *V. cholerae*. After colony purification, all insertions, deletions, and plasmid constructs were verified by PCR and Sanger sequencing.

### Phage plaque assays

*V. cholerae* cultures in stationary phase, which were grown from plates to an optical density >1 at 600 nm (OD_600_), were back-diluted to OD_600_ = 0.05 in LB with chloramphenicol and grown at 37°C with aeration. Once the culture reached OD_600_ = 0.2, it was induced with 1 mM IPTG and 1.5 mM theophylline for 20 minutes until OD_600_ = 0.3. For spot assays, *V. cholerae* was added to 0.5% LB agar containing inducer and chloramphenicol and poured on a plate. Once solidified, 3 µL spots of 10-fold serial dilutions of ICP1_2006_Dha_E_ΔCRISPRΔcas2-3 (referred to as ICP1 for simplicity) were added. Plates were left to dry and then placed in the incubator at 37°C overnight. For plaque assays, which were used to quantify the efficiency of plaquing, 50 µL of induced *V. cholerae* at OD_600_ = 0.3 were mixed with 10 µL of 10-fold serial dilutions of ICP1 for 7 min before being added to a 6-well plate containing 0.5% LB agar with inducer and chloramphenicol. Plates were dried, then incubated overnight at 37°C. Efficiency of plaquing was calculated by comparing the number of plaques formed on *V. cholerae* with p-*sepA* compared to an empty vector control across three biological replicates.

### PLE4 particle purification, TEM, and particle measurements

All steps for PLE4 particle purification, TEM imaging, and particle measurements in Fiji (45) were conducted as previously described (11). Briefly, lysates of ICP1-infected PLE4(+) *V. cholerae* were treated with benzonase (0.25 units mL⁻¹) and micellar mix (chloroform, methanol, 25 mM sodium citrate, and 10 mM sodium deoxycholate), then subjected to high-speed centrifugation to concentrate the virions. Virions were purified via bench-top gel filtration chromatography on a Bio-Rad Poly-Prep column packed with Bio-Gel P-10 resin. Fractions (∼100 µL) were collected and screened for PLE4 transduction, with high-titer fractions visually confirmed using transmission electron microscopy (TEM). PLE4 particle tails were then measured using Fiji (45). TEM, Western blots, and particle measurements were performed on two biological replicates.

### PLE transduction assays

PLE transductions were performed as previously described (11, 24). Donor strains containing PLEs, marked with a kanamycin resistance cassette downstream of the last gene, were grown to saturation, back-diluted to OD_600_ = 0.05 in 2 mL of LB broth, grown to OD_600_ = 0.3 at 37°C, and infected with ICP1 at an MOI of 2.5 for 5 min. Cells were washed twice by centrifugation at 5,000 x g for 2 min to remove unbound phage, resuspended in 1 mL LB + 10 mM MgSO_4,_ and incubated at 37°C with aeration for 30 min. Generated lysates were treated with 20 µL of chloroform and centrifuged at 5000 x g for 15 min at 4°C to remove bacterial debris. Recipient strains were grown to saturation for 5-6 hours. Chloramphenicol was added to strains harboring p-EV or p-*sepA*, and recipient strains were supplemented with 10 mM MgSO_4_ and induced with 1 mM IPTG and 1.5 mM theophylline for 30 min before adding the PLE-containing lysate for transductions. 20 µL of lysate was added to 180 µL of the induced recipient and incubated at 37°C with shaking (200 rpm) for 20 min. The mixtures were then diluted and plated on LB agar plates with the appropriate antibiotics (kanamycin and chloramphenicol, or kanamycin only when plasmids were not present in recipient strains). Plates were incubated at 37°C overnight, and colonies were counted and normalized to OD_600_ after washes to calculate transductants per milliliter of donor lysate. Transduction efficiency was calculated by comparing transduction into p-*sepA* to p-EV across three biological replicates.

### Subcellular fractionation

The method for separating cytoplasmic and membrane fractions was adopted from Cian *et. al.* (46). Overnight saturated *V. cholerae* cultures harboring p-*sepA* or p-*ompU* were back-diluted to OD_600_ = 0.05 in 1 L of LB broth with chloramphenicol, grown until OD_600_ = 0.3, and induced with 1 mM IPTG and 1.5 mM theophylline for 30 min until OD_600_ ∼ 0.6-0.8. Pellets were collected by centrifugation at 10,000 x g for 10 min at 4°C. Samples were then kept on ice for all subsequent steps. Pellets were resuspended in 12.5 mL of Buffer A (0.5 M sucrose, 10 mM Tris-HCl, pH 7.5) + 180 μL of Lysozyme (10 mg/mL) + 12.5 mL of EDTA (1.5 mM), and centrifuged at 10,000 x g for 10 min at 4°C. The supernatant was discarded, and the pellet was resuspended in 5 mL of Buffer B (0.2 M sucrose, 10 mM Tris-HCl, pH 7.5) + 55 μL of MgCl_2_ (1M) + 0.5 μL of Benzonase (25KU) + 0.5 μL of protease inhibitor (1x). Each sample was sonicated (20s on, 10s off, amplitude at 20%) on ice for 30 min, centrifuged at 5,000 x g for 10 min to remove remaining intact cells, and the supernatants were collected and stored at 4°C overnight. These supernatants were used as the whole-cell lysate (WCL) input for the Western blot. The total membrane fraction was collected by ultracentrifugation of 5 mL of supernatant at 35,000 RPM for 1:30 hours (h) at 4°C. The resulting supernatant was collected as the cytoplasmic fraction, while the pellet was the total membrane fraction. The membrane fraction was resuspended in 10 mM Tris-HCl, pH 7.5. Cytoplasmic and membrane fractions were stored at -20°C for Western blot.

### Western blots

The total protein concentration of subcellular fractionation samples was quantified using a Pierce bicinchoninic acid (BCA) protein assay kit (Thermo). Laemmli buffer (2x) was mixed with 40 µg of sample for the SepA-StrepII blot, 20 µg for the OmpU-StrepII blot, and 10 µg for the RpoA blot, and then boiled at 98°C for 10 min. Samples were loaded onto a Mini-PROTEAN TGX Precast Gel any kD (Bio-Rad), transferred to a Mini-size PVDF membrane (Bio-Rad) using a Trans-Blot Turbo system (Bio-Rad), and blocked overnight at 4°C in 0.5% skim milk in Tris-buffered saline with Tween (TBST). After three washes with TBS, the blots were incubated for 3 h at room temperature with the primary antibodies α-StrepII (Sigma) at a 1:3000 dilution or α-RpoA (BioLegend) at a 1:1500 dilution and for 45 min with a secondary goat α-mouse-HRP antibody (Bio-Rad) at a 1:5000 dilution. Blots were developed in ECL chemiluminescence reagent (Bio-Rad) and imaged on Bio-Rad ChemiDoc. Uncropped blots can be found in Fig. S5B.

For the SepA expression level experiment presented in Fig. 4C, *V. cholerae* strains harboring p-EV or p-*sepA* were grown in LB with chloramphenicol at 37°C for 5-6 h and induced with IPTG and theophylline for 30 min. These strains were used as transduction recipients in Fig. 4B, and 500 µL were pelleted and placed in -20°C until western blot analysis, following the same steps as described above. The native expression strain was grown to OD_600_ = 0.3, infected with ICP1 at an MOI of 2.5. Samples (2 mL) were collected pre-infection and 18 min post-infection with an equal volume of ice-cold methanol and centrifuged at 5,000 x g for 3 min. Pellets were placed at -20°C until western blot analysis, as described above. The total protein concentration of each sample was calculated, and approximately 10 µg was loaded for p-*sepA* samples, while ∼100-150 µg was loaded for the native expression samples to maximize capturing SepA expression. Blots were incubated with the primary antibodies α-StrepII (Sigma) at a 1:3000 dilution or a custom peptide α-TcaP antibody (GenScript) at a 1:600 dilution. The secondary goat α-mouse-HRP antibody (Bio-Rad) was used to probe the SepA-StrepII blot, while a goat α-rabbit-HRP secondary antibody (Bio-Rad) was used to probe the TcaP blot. Uncropped blots can be found in Fig. S6.

### PLE adsorption assay

PLE1 and PLE4 lysates were prepared as described above under PLE transduction assays. *V. cholerae* strains harboring p-EV and p-*sepA* were grown for 5-6 h in LB with chloramphenicol at 37°C with aeration and induced with IPTG and theophylline for 30 min. To allow for adsorption, PLE lysates were added to 1 mL of the induced saturated cultures at an MOI of approximately 0.01, and the mixture was incubated at 37°C for 5 min. The culture was centrifuged at 5,000 x g for 3 min; the supernatant containing unbound PLE particles was collected, treated with chloroform, and then centrifuged at 5,000 x g for 15 min at 4°C to remove bacterial debris. Input PLE1 and PLE4 lysate, as well as unbound PLE1 and PLE4 lysate, were titered through a transduction assay into a spectinomycin-resistant *V. cholerae* strain. Colonies that grew on plates with kanamycin and spectinomycin were counted to calculate the number of transductants per mL of PLE lysate. Percent adsorption was calculated as 100 – (unbound PLE / total input PLE particles) %

## ACKNOWLEDGEMENTS

We would like to thank current and former Seed Lab members for helpful discussion and feedback on this project, especially Zoe Netter and Caroline Boyd for their thoughtful ideas and support. We thank the staff at the electron microscopy facility at the University of California, Berkeley. The project described was supported by Grant number R01AI153303 to K.D.S from the National Institute of Allergy and Infectious Diseases of the National Institutes of Health. Its contents are solely the responsibility of the authors and do not necessarily represent the official views of the National Institute of Allergy and Infectious Diseases or NIH. This work was supported in part by funding to K.D.S. as a Biohub, San Francisco, Investigator and by the Miller Institute for Basic Research in Science, University of California, Berkeley.

